# Neuronal dense-core vesicles contain and deliver trans-synaptic organizers

**DOI:** 10.64898/2026.12.08.771371

**Authors:** Carlos Pascual-Caro, Romane Guhl, Christopher Parperis, Ellis Chartley, Maya Faour, Nelson Rebola, Christophe Leterrier, Jaime de Juan-Sanz

## Abstract

The molecular specificity of neuronal connections is encoded by trans-synaptic organizers which, once exposed at the synaptic surface, establish and preserve synapses. However, how neurons govern organizer abundance and function remains poorly understood. Here we demonstrate that dense-core vesicles contain trans-synaptic organizers and deploy them during neuronal firing, conferring seconds-scale control over trans-synaptic landscapes. We reveal that trans-synaptic interactions, long viewed as relatively stable, are instead rapidly modulated by neuronal activity.

## Main

Neural computations and behavior emerge from precise synaptic connectivity^1^, which is built through specific molecular interactions across the synaptic cleft^2–5^ and sculpted by neuronal activity^6–11^. However, while the field has extensively characterized the molecular logic of synapse organizer–receptor interactions, how neurons control spatiotemporal surface abundance of synaptic organizers to enable connectivity remains largely unknown. Previous studies have shown that neuronal firing influences the abundance of selected trans-synaptic organizers, indicating that neuronal activity can influence synaptic cleft remodeling^12–17^. However, abolishing neurotransmitter release by specifically blocking synaptic vesicle (SV) exocytosis leaves much of synaptogenesis surprisingly intact^18–20^, indicating that activity-dependent mechanisms influencing synapse formation do not necessarily require neurotransmitter release^21–23^. How neuronal activity can influence synapse formation without requiring neurotransmission remains unresolved.

Neuronal activity not only drives presynaptic SV exocytosis, but also dense-core vesicle (DCV) exocytosis. DCVs contain neuropeptides, neurotrophic factors and monoamines, molecules whose secretion shapes brain development and influences synaptic plasticity in the adult brain^24–26^. Although it has been known for decades that the DCV “dense core” is largely a consequence of the proteinaceous cargo that stains dark in electron microscopy, the precise content of neuronal DCVs remains undefined. We hypothesized that presynaptic DCVs store trans-synaptic organizers, enabling activity-driven organizer deployment at the synaptic cleft within seconds and thereby coupling neuronal activity to synapse assembly independently of neurotransmitter release.

To test whether activity induces presynaptic exocytosis of organizers, we built a library to express individually more than 20 pHluorin-tagged secreted organizers. We used pHluorin to leverage its ∼100-fold increase in fluorescence upon exposure to extracellular pH, which provides sufficient sensitivity to detect single-vesicle exocytosis events^27,28^. Our library contained organizers from diverse families (Fig. 1A), including Neuronal pentraxins (NPTX)^29–31^, Cerebellins (Cbln)^32,33^, Carbonic anhydrase-related proteins (CA)^34^, Complement 1q-like (C1ql)^35–37^, Neurexophillins (NXPH)^38,39^, Noelins/Olfactomedins^40–42^, Family with Sequence Similarity 19 member A (FAM19A)^43,44^, Cartilage acidic protein (CRTAC)^45^, Tissue Inhibitor Of Metalloproteinases (TIMP)^46^ or Leucine-rich glioma inactivated (LGI)^47,48^. Using rodent excitatory cortical neurons, we co-expressed pHluorin-tagged organizers with the presynaptic marker mRuby3–synapsin and used field stimulation trains to quantify single-presynapse exocytosis events (See methods, Fig. 1B, C)^49–51^. Remarkably, our experiments showed that many different organizers from different families underwent activity-driven translocation (Fig. 1D), with exocytosis events strongly enriched at synapses rather than in non-synaptic axonal regions (Fig. 1E, F), as exemplified by c1ql2-pHluorin (Fig. 1C) and other organizers (Extended Data Fig. 1A). Before stimulation, most organizers appeared retained intracellularly within presynaptic boutons (Extended Data Fig. 1D), positioning them for rapid activity-evoked delivery to the synaptic surface. The overall result of our functional screen showed robust presynaptic translocation of NPTX2, CA10, C1ql1, C1ql2, C1ql3, C1ql4, NXPH1, Noelin1, TIMP3, and confirmed previous work on LGI1^16^, NPTX1^17^ and Cbln1^15^ (Fig. 1D). Negative results of the screen should be interpreted cautiously, as ectopic expression in an inappropriate neuronal subtype may impair organizer localization and prevent detectable exocytosis. These results establish that activity-evoked synaptic translocation is a broadly conserved feature across evolutionarily diverse trans-synaptic organizer families.

**Figure 1.**
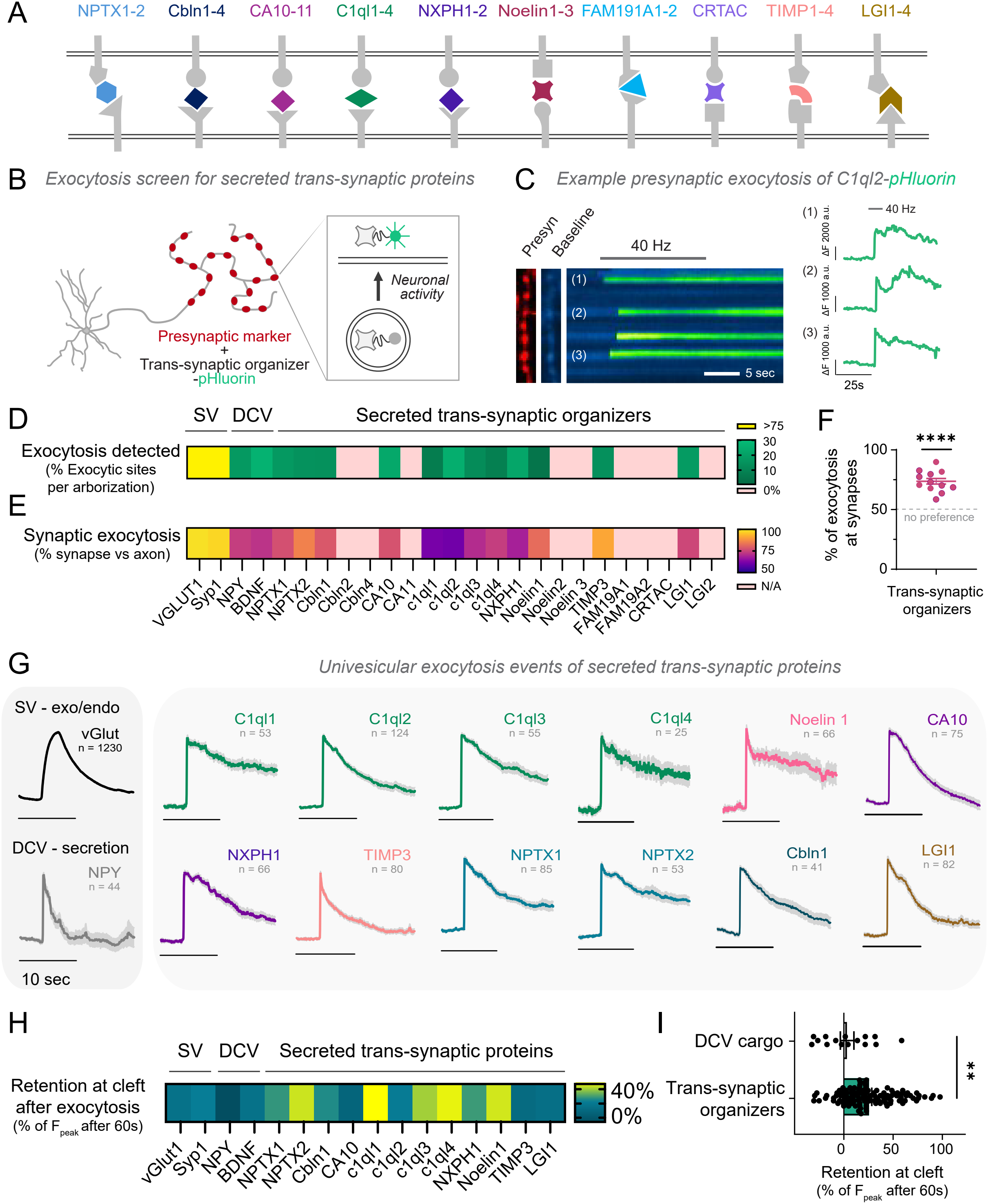
Activity-driven presynaptic translocation of secreted trans-synaptic organizers. **A)** Schematic representation of the library of pHluorin-tagged secreted trans-synaptic organizers used in this study, grouped by protein family: Neuronal pentraxins (NPTX1-2), Cerebellins (Cbln1-4), Carbonic anhydrase-related proteins (CA10-11), Complement 1q-like (C1ql1-4), Neurexophilins (NXPH1-2), Noelins/Olfactomedins (Noelin1-3), Family with Sequence Similarity 19 members (FAM191A1-2), Cartilage acidic protein (CRTAC), Tissue Inhibitor of Metalloproteinases (TIMP1-4) and Leucine-rich glioma inactivated proteins (LGI1-4). **B)** Schematic of the experimental approach. Each pHluorin-tagged organizer was co-expressed with mRuby3–Synapsin1a as a presynaptic marker in excitatory cortical neurons. Neuronal activity was evoked by field stimulation to detect single-presynapse translocation events. **C)** Representative example of C1ql2-pHluorin translocation. Left, presynaptic sites identified by mRuby3–Synapsin1a (red) and corresponding pHluorin fluorescence kymographs during baseline and 40 Hz stimulation. Right, representative ΔF traces from three individual boutons (1–3) showing asynchronous exocytosis events during stimulation. **D)** Results of the translocation screen, showing the percentage of exocytic boutons per arborization for each pHluorin-tagged protein, including SV reporters (vGlut1, Synaptophysin), DCV cargoes (BDNF, NPY) and secreted organizers. Data are represented as a color-coded matrix. **E)** Spatial distribution of exocytosis events, showing the percentage of events occurring at synapses versus non-synaptic axonal regions for each construct. N/A indicates constructs for which insufficient events were detected. **F)** Pooled quantification of the percentage of exocytosis events occurring at synapses across all trans-synaptic organizers. The dashed line at 50% indicates no preference for synaptic exocytosis. Statistical significance was assessed using a one sample t test (****P < 0.0001; n = 12 proteins or trans-synaptic organizers). **G)** Averaged univesicular exocytosis events for each secreted trans-synaptic organizer, synchronized to the peak of the response. n= number of univesicular fusion events shown. SV (vGlut1, n = 1230) and DCV (NPY, n = 44) are shown as controls depicting exo/endocytosis or secretion, respectively. **H)** Color-coded matrix showing retention of each pHluorin-tagged protein at the synaptic cleft after exocytosis, expressed as the percentage of peak fluorescence remaining after 60 s and shown in a pseudocolor scale ranging from 0% to 40%. **I)** Quantification of synaptic cleft retention after exocytosis, comparing DCV cargoes and trans-synaptic organizers. Statistical significance was assessed using an unpaired t test (**P = 0.0036; n = 15 DCV cargo (NPY and BDNF) and n = 111 organizers (NPTX1, NPTX2, Cbln1, CA10, C1ql1, C1ql2, C1ql3, C1ql4, NXPH1, Noelin 1, TIMP3, LGI1). Each n number represents the average synaptic retention from individual neurons). Data are represented as mean ± s.e.m.

For all the organizers, exocytosis events occurred asynchronously, with boutons responding over a broad temporal window extending up to 30 seconds after stimulation onset (Fig. 1C; Extended Data Fig. 1A). This pattern was dramatically different from synchronous SV exocytosis (Extended Data Fig. 1B), yet was similar to asynchronous DCV exocytosis (Extended Data Fig. 1C). Analysis of individual exocytosis events across trans-synaptic organizers revealed dynamics consistent with both univesicular and multivesicular fusion, with relative contributions of the two modes that were indistinguishable from those of canonical DCV cargoes (Extended Data Fig. 2A). A series of representative examples of translocation in different organizers, showing one or multiple exocytosis events are shown in Extended Data Fig. 2B, C. To support the physiological relevance of these exocytosis events, we stimulated selected candidates to mimic physiological firing paradigms, such as firing at 20 Hz for 1 s^52^, which showed clear translocation of organizers, although in this case events were less abundant and corresponded mostly to univesicular exocytosis (Extended Data Fig. 2D, E).

To define the temporal profile of organizer translocation at synapses, we synchronized univesicular exocytosis events and averaged them (Fig. 1G). This analysis revealed that organizers often remained at release sites after exocytosis, in contrast to the transient behavior of secreted DCV cargo (e.g. NPY), as shown by quantifying surface synaptic enrichment one minute after stimulation (Fig. 1H, I). These data indicate that neuronal activity can rapidly modulate the synaptic surface abundance of secreted organizers on a timescale of seconds. Because SVs are the best-established source of activity-dependent protein delivery to the synaptic cleft, we asked whether organizers reside in SVs. We first compared exocytosis onset latencies for two SV reporters (vGlut and synaptophysin-1), two canonical DCV cargoes (NPY and BDNF), and each responsive trans-synaptic organizer. We observed that while SV fusion occurred with essentially no lag, both DCVs and organizer-containing vesicles exhibited a mean exocytosis delay of ∼5 s (Fig. 2A, B). We next blocked vesicular H^+^-ATPase activity with bafilomycin to test whether neurotransmitter transporter-associated H^+^ leak^16,53^ alkalinizes organizer-containing vesicles. pHluorin-tagged SV proteins reported vesicular alkalinization as expected, whereas DCV reporters and nine different pHluorin-tagged trans-synaptic organizers did not (Fig. 2C, D), indicating that DCVs and organizer-containing vesicles lack neurotransmitter transporters. Finally, we estimated intraluminal pH for each case. SVs were highly acidic (pH ∼5.8), as previously reported^53–55^, whereas DCVs were less acidic (pH ∼6.1), consistent with DCV pH measurements in chromaffin cells^56^. Organizer-containing vesicles presented an estimated luminal pH of ∼6.1, indistinguishable from DCVs but significantly less acidic than SVs (Fig. 2E). Lastly, using NPTX1 as a representative organizer, we found that while SVs were efficiently mobilized by a few action potentials, NPTX1 exocytosis required stronger stimulation, indicating that organizer deployment is preferentially recruited by stronger activity (Fig. 2F), similar to DCVs^27,57^.

**Figure 2.**
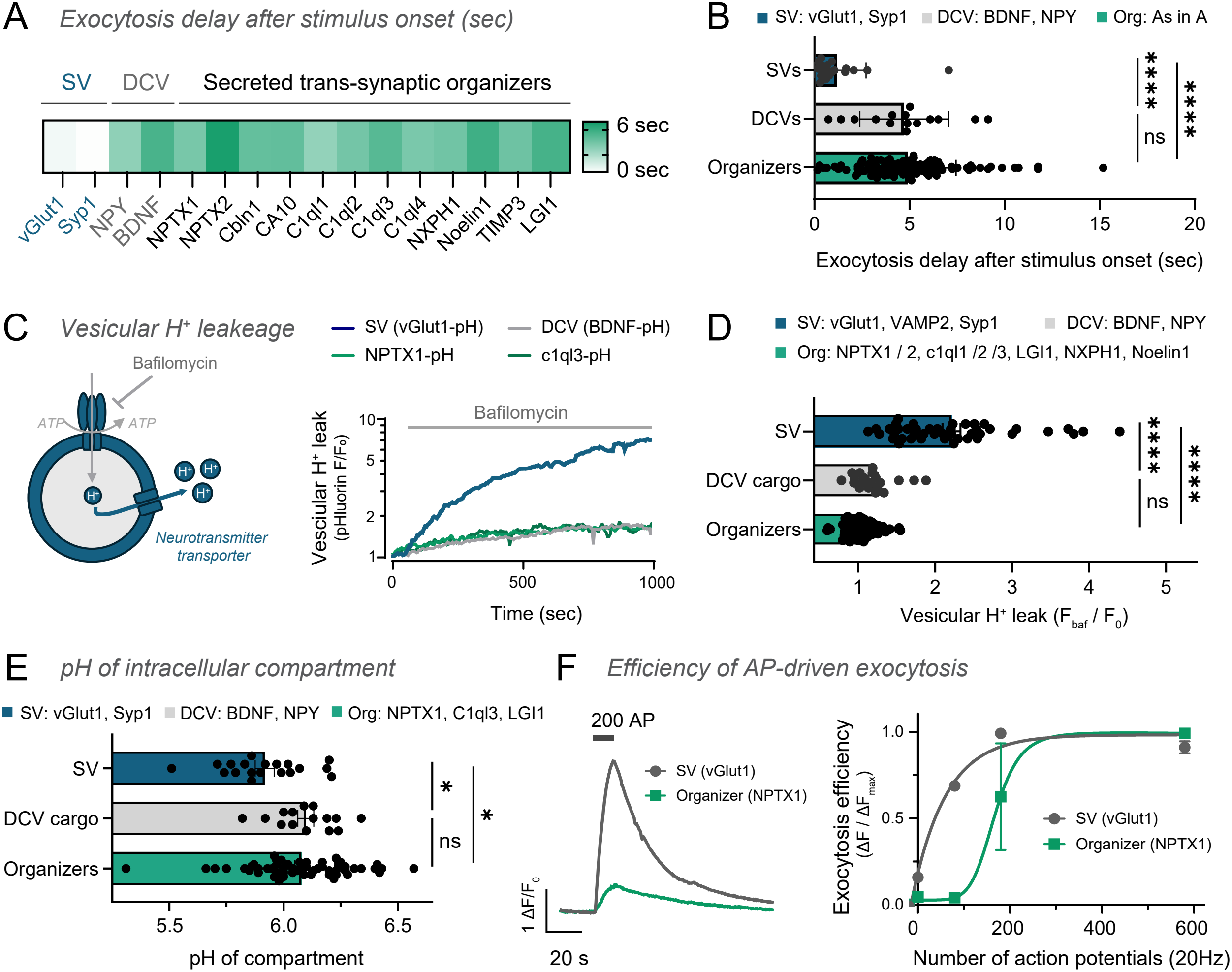
Organizer-containing organelles are indistinguishable from DCVs. **A)** Mean exocytosis latency for each pHluorin-tagged trans-synaptic organizer. First-event latencies were measured at individual boutons, averaged within each neuron, and then averaged across neurons. Data are represented by a color-coded matrix, with the color scale indicating exocytosis latency from 0 to 6 s. **B)** Delay comparison for SV reporters (vGlut1 and Syp1), DCV cargoes (BDNF and NPY) and secreted organizers (NPTX1, NPTX2, Cbln1, CA10, C1ql1, C1ql2, C1ql3, C1ql4, NXPH1, Noelin 1, TIMP3, LGI1). Statistical significance was assessed using a Kruskal–Wallis test (****P < 0.0001; n = 20 SV, 15 DCV and 111 organizers neurons; H = 35.99), followed by Dunn’s multiple-comparisons test: SV versus DCV, ****P < 0.0001; DCV versus organizers, n.s. P > 0.9999; SV versus organizers, ****P < 0.0001. **C)** Left, schematic of vesicular H^+^ leak through neurotransmitter transporters, revealed by inhibition of V-ATPase with bafilomycin. Right, representative trace showing progressive alkalinization by bafilomycin of vGlut1-pHluorin vesicles but minimal alkalinization of BDNF-pHluorin, NPTX1-pHluorin and C1ql3-pHluorin vesicles. **D)** Comparison of vesicular H^+^ leak after bafilomycin treatment for SV reporters (vGlut1, Syp1 and VAMP2), DCV cargoes (BDNF and NPY) and secreted organizers (NPTX1, NPTX2, C1ql1, C1ql2, C1ql3, LGI1, NXPH1 and Noelin 1). Statistical significance was assessed using a Kruskal–Wallis test (*P < 0.0001; n = 44 SV, 20 DCV and 90 organizer neurons; H = 88.26), followed by Dunn’s multiple-comparisons test: SV versus DCV, ****P < 0.0001; DCV versus organizers, P > 0.1357; SV versus organizers, ****P < 0.0001. **E)** Comparison of luminal pH of intracellular compartments containing SV reporters (vGlut, Syp1), DCV cargoes (NPY, BDNF) or secreted organizers (NPTX, C1ql3). Statistical significance was assessed using a Kruskal–Wallis test (**P = 0.0063; n = 18 SV, 15 DCV and 24 organizers neurons; H = 10.14), followed by Dunn’s multiple-comparisons test: SV versus DCV, *P = 0.0152; DCV versus organizers, n.s. P > 0.9999; SV versus organizers, *P = 0.0191. In B, D and E, pHluorin reporters were grouped by vesicle class to compare SVs, DCVs and organizer-containing organelles at the organelle-class level rather than by individual reporters. **F)** Left, representative ΔF/F responses evoked by 200 action potentials at 20 Hz for vGlut1-pHluorin and NPTX1-pHluorin. Right, stimulus-response relationship showing the efficiency of AP-driven exocytosis as a function of action potential number. Data are represented as the mean ± s.e.m.

Together, these functional signatures suggested that organizer-containing vesicles are DCVs. We next used 2-color 3D-STORM to confirm trans-synaptic organizers localization to presynaptic DCVs. Neurons expressing organizers C1ql3-pH or NPTX1-pH were immunolabeled for synaptophysin to identify boutons, MAP2 to mark dendrites, and chromogranin B (ChrB) or VAMP2 as markers for DCVs and SVs, respectively. In individual boutons, C1ql3 and NPTX1 formed discrete puncta that overlapped extensively with ChrB-positive structures (Fig. 3A, B), with little overlap with VAMP2 (Extended Data Fig. 3A, B). As a DCV cargo control, NPY overlapped with ChrB to a similar extent as NPTX1 and C1ql3 (Extended Data Fig. 3C). Quantification of volumetric overlap confirmed strong colocalization of C1ql3 and NPTX1 with ChrB and minimal overlap with VAMP2 (Fig. 3C), showing that organizers are contained in presynaptic DCVs.

**Figure 3.**
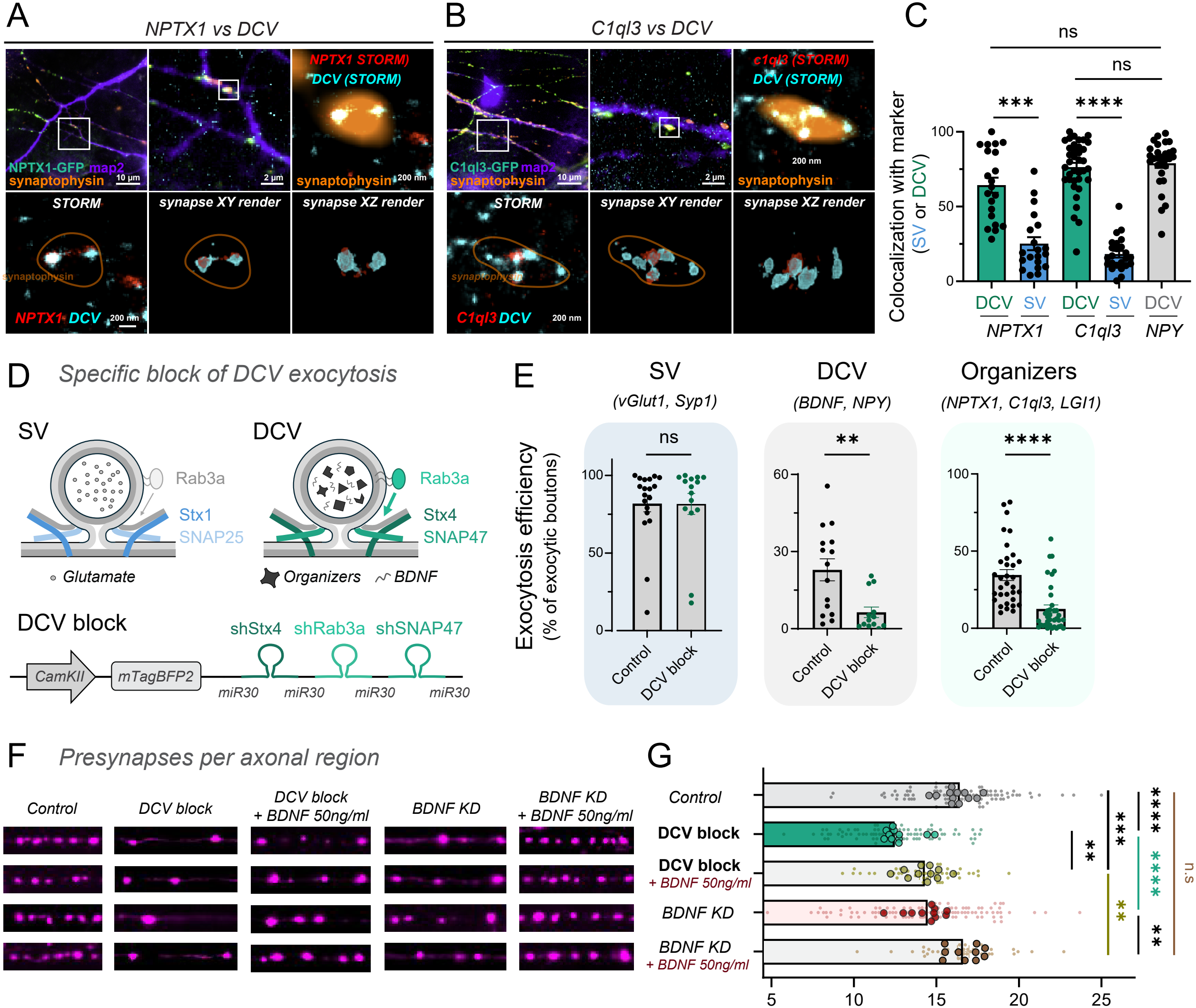
Organizer-containing DCVs promote presynapse formation. **A, B)** Representative images of neurons expressing NPTX1-pHluorin (A) or C1ql3-pHluorin (B) stained for GFP, with dendrites labelled by MAP2 and presynaptic sites labelled by synaptophysin. Zoomed 3D-STORM images show presynaptic NPTX1 or C1ql3 colocalization with Chromogranin B, a DCV marker, displayed as raw STORM images and XY/XZ renders. Scale bars, 10 μm, 2 μm and 200 nm as indicated in each image. **C)** Quantification of colocalization of NPTX1, C1ql3 and NPY with SV or DCV markers. NPTX1 and C1ql3 showed greater colocalization with DCV markers than with SV markers, with DCV colocalization values not significantly different from those of the canonical DCV cargo NPY. Statistical significance was assessed using a Kruskal–Wallis test (****P < 0.0001; H = 79.89), followed by Dunn’s multiple-comparisons test: NPTX1_DCV_ versus NPTX1_SV_, ***P = 0.0004; n = 21 and 20; C1ql3_DCV_ versus C1ql3_SV_, ****P < 0.0001; n = 37 and 24; NPTX1_DCV_ versus NPY_DCV_, n.s. P = 0.4721; n = 21 and 29. C1ql3_DCV_ versus NPY_DCV_, n.s. P > 0.9999; n = 37 and 29; n represents boutons analyzed. **D)** Schematic of the strategy to block DCV exocytosis. DCV release was perturbed by combined knockdown of Stx4, Rab3a and SNAP47 (DCV block). **E)** Exocytosis efficiency was measured by quantifying the percentage of boutons of a single arborization undergoing detectable exocytosis. DCV block did not affect SV exocytosis (vGlut1 and Syp1), but significantly reduced exocytosis efficiency of DCVs (BDNF and NPY) and secreted organizers (NPTX1, C1ql3 and LGI1). Statistical significance was assessed using a two-tailed Mann–Whitney U-test: SV control versus DCV block, n.s. P = 0.7135, n = 19 and 15 neurons, U = 131.5; DCV control versus DCV block, **P = 0.0013, n = 15 and 13 neurons, U = 30; organizers control versus DCV block, ****P < 0.0001, n = 33 and 39 neurons, U = 180. **F)** Representative axonal regions showing presynaptic puncta in control neurons, BDNF KD neurons, BDNF KD neurons supplemented with BDNF, DCV block neurons and DCV block neurons supplemented with BDNF. **G)** Quantification of presynapse density, measured as the number of presynapses per 100 μm of axon, under the conditions shown in F. Statistical significance was assessed using an ordinary one-way ANOVA (F(4,366) = 26.77, P < 0.0001; n = 97, 85, 44, 103 and 42 axonal regions for control, DCV block, DCV block + BDNF, BDNF KD and BDNF KD + BDNF, respectively), followed by Tukey’s multiple-comparisons test: control versus DCV block, ****P < 0.0001; control versus BDNF KD + BDNF, n.s. P = 0.9952; control versus DCV block + BDNF, ***P < 0.0006; DCV block versus DCV block + BDNF, **P = 0.0056; DCV block versus BDNF KD, ****P < 0.0001; DCV block + BDNF versus BDNF KD + BDNF, **P = 0.0018; BDNF KD versus BDNF KD + BDNF, ***P = 0.0005. Data are represented as the mean ± s.e.m. Values of averaged synapse numbers per neuron are shown on top with larger dots.

Together, release kinetics, vesicular pH, H^+^ leak measurements and super-resolution localization indicated that neuronal activity deploys trans-synaptic organizers through presynaptic DCV exocytosis. To test whether this pathway contributes to synapse formation, we first sought to disrupt organizer-containing DCV exocytosis while preserving SV fusion. Guided by known regulators of neuronal DCV exocytosis and by our previous work on LGI1^16^, we targeted Rab3a^57^, SNAP47^58^ or Stx-4^16^. We evoked activity-driven NPTX1-pH exocytosis and found it to be partially blocked by individual knockdowns of these proteins (Extended Data Fig. 3D), whereas SV exocytosis remained unaffected (Extended Data Fig. 3E). We next generated a single plasmid to knockdown Rab3a, SNAP47 and Stx-4 simultaneously (Extended Data Fig. 3F, G) to strongly block DCV but not SV exocytosis (Fig. 3D). This DCV-block system affected neither SV exocytosis (Fig. 3E) nor glutamate release (Extended Data Fig. 3H), while severely impairing DCV exocytosis measured with pHluorin-tagged BDNF and NPY, and organizer exocytosis measured with LGI1, C1ql3 and NPTX1 (Fig. 3E; Extended Data Fig. 4A). As controls, we blocked exocytosis of multi-vesicular bodies through double KD of Rab27^59^ and Ykt6^60^, which blocked neither vGlut1 nor NPTX1 exocytosis (Extended Data Fig. 4B), and we confirmed that DCV block did not induce a pH change in DCVs (Extended Data Fig. 4C). Taken together, these results functionally confirmed DCV-mediated organizer deployment. We next quantified synapse density after blocking DCV exocytosis. However, because DCVs also release the synaptogenic factor BDNF, synaptic defects after DCV block could reflect loss of BDNF rather than loss of organizer deployment. We therefore benchmarked the DCV block against BDNF loss and rescue. BDNF knockdown reduced synapse density, and this deficit was fully rescued by exogenous BDNF. By contrast, DCV block caused a significantly larger reduction in synapse density that could not be rescued by BDNF addition (Fig. 3F, G). Thus, DCV exocytosis supports synapse formation through a mechanism that cannot be explained by BDNF secretion alone, consistent with activity-dependent co-deployment of BDNF and trans-synaptic organizers from presynaptic DCVs.

Together, our findings redefine neuronal DCVs as carriers of trans-synaptic organizers, linking neuronal activity to fast remodelling of the synaptic cleft composition within seconds. Thus, trans-synaptic interactions are not only governed by organizer expression, binding specificity or affinity, but also by activity-driven spatiotemporal control of organizer abundance, providing a previously unrecognized layer of regulation. Unlike classical DCV cargoes, organizers persisted at release sites after fusion, allowing DCV exocytosis to leave a local molecular trace of recent activity at individual boutons. Thus, neuronal DCVs do not only broadcast trophic or neuromodulatory signals, but can also provide essential trans-synaptic proteins at the cleft to tune on demand synapse architecture.

The presence of organizers in DCVs suggests a combinatorial mechanism for synaptic specification. Rather than trafficking each synaptogenic cue independently, presynaptic DCVs can co-deliver trophic factors and different trans-synaptic organizers as local molecular ensembles, allowing neuronal activity to deploy coordinated combinations of cues at selected boutons. Presynaptic DCV exocytosis could therefore drive synapse remodelling without requiring neurotransmitter release to serve as the instructive signal, providing an explanation for why reducing excitability across diverse synaptic connections impairs synapse formation^6–10^ yet blocking neurotransmitter release does not^18–20,23^. Moreover, the sparse translocation of organizers across individual arborizations will favor synapse heterogeneity, a central factor shaping network dynamics and stability^61,62^, positioning DCVs as contributing factors to the computational capacity of the brain. Thus, neuronal activity may shape synaptic specificity by probabilistically assigning organizer-containing DCVs to individual boutons, converting firing history into local molecular heterogeneity across the axonal arbor.

## Materials and methods

### Lead contact

Requests for further information, resources, data or reagents should be directed to the lead contact, Dr. Jaime de Juan-Sanz, who is available at, and will facilitate these inquiries. Plasmids generated in this work are available at addgene.org unless otherwise noted.

### Resources Table

| **Reagent or Resource** | **Source** | **Identifier** |
|---|---|---|
| **Experimental models: Organisms/Strains** |  |  |
| Sprague-Dawley Rat | Charles River | Strain: Crl:CD(SD) |
| **Antibodies** |  |  |
| Rabbit anti-beta Actin | Thermo Fisher Scientific | PA5-85271 |
| Mouse anti-Rab3 | Synaptic Systems | 107011 |
| Rabbit anti-SNAP47 | Synaptic Systems | 111403 |
| Rabbit anti-Syntaxin4 | Synaptic Systems | 110043 |
| Rabbit anti-BDNF | Abcam | 226843 |
| Rabbit anti-Chromogranin B | Synaptic Systems | 259103 |
| Mouse anti-Synaptobrevin2 | Synaptic Systems | 104211 |
| Guinea pig anti-Synaptophysin | Synaptic Systems | 101308 |
| Mouse anti-GFP | Abcam | Ab1218 |
| Rabbit anti-GFP | Abcam | Ab290 |
| Chicken anti-Map2 | Synaptic Systems | 188006 |
| Donkey anti-chicken DL405 | Jackson | 703-475-155 |
| Goat anti-guinea pig AF555 | Invitrogen | A21435 |
| Donkey anti-mouse AF647 | Invitrogen | A31571 |
| Donkey anti-rabbit AF647 | Invitrogen | A31573 |
| Donkey anti-rabbit CF680 | Biotium | BTM20820 |
| Donkey anti-mouse CF680 | Biotium | BTM20819 |
| Goat anti-Rabbit IgG (H+L)-HRP | BioRad | 1706515 |
| Goat anti-Mouse IgG (H+L)-HRP | BioRad | 1706516 |
| **Recombinant DNA** |  |  |
| mRuby3-Synapsin1a | Gift from Timothy A. Ryan | Addgene Plasmid #187896 |
| Synaptophysin-pHluorin | Pulido et al.<sup>53</sup> | N/A |
| vGlut1-pHluorin | Bae et al.<sup>63</sup> | N/A |
| NPY-pHluorin | This paper | Addgene Plasmid #257986 |
| BDNF-pHluorin | This paper | Addgene Plasmid #257985 |
| NPTX1-pHluorin | Pascual-Caro et al.<sup>17</sup> | Addgene Plasmid #217974 |
| NPTX2-pHluorin | This paper | Addgene Plasmid #257976 |
| Cbln1-pHluorin | Gift from M. Yuzaki<sup>15</sup> | N/A |
| Cbln2-pHluorin | This paper | N/A |
| Cbln4-pHluorin | This paper | N/A |
| CA10-pHluorin | This paper | Addgene Plasmid #257984 |
| CA11-pHluorin | This paper | N/A |
| C1ql1-pHluorin | This paper | Addgene Plasmid #257977 |
| C1ql2-pHluorin | This paper | Addgene Plasmid #257978 |
| C1ql3-pHluorin | This paper | Addgene Plasmid #257979 |
| C1ql4-pHluorin | This paper | Addgene Plasmid #257980 |
| NXPH1-pHluorin | This paper | Addgene Plasmid #257983 |
| Noelin1-pHluorin | This paper | Addgene Plasmid #257982 |
| Noelin2-pHluorin | This paper | N/A |
| Noelin3-pHluorin | This paper | N/A |
| FAM19A1-pHluorin | This paper | N/A |
| FAM19A2-pHluorin | This paper | N/A |
| CRTAC-pHluorin | This paper | N/A |
| TIMP3-pHluorin | This paper | Addgene Plasmid #257981 |
| LGI1-pHluorin | Cuhadar et al.<sup>16</sup> | Addgene Plasmid #185537 |
| LGI2-pHluorin | This paper | N/A |
| CamKII-TagBFP2-miR30:Stx4_Rab3a_Snap47-shRNAs | This paper | Addgene Plasmid #257987 |
| CamKII-TagBFP2-miR30-Bdnf-shRNA | This paper | N/A |
| CamKII-TagBFP2-miR30-Stx4-shRNA | This paper | N/A |
| CamKII-TagBFP2-miR30-Rab3a-shRNA | This paper | N/A |
| CamKII-TagBFP2-miR30-SNAP47-shRNA | This paper | N/A |
| CamKII-TagBFP2-miR30-Rab27a_YKt6-shRNA | This paper | N/A |
| CamKII-TagBFP2-miR30-scramble-shRNA | This paper | Addgene Plasmid #257988 |
| hSyn-iGluSnFR3-v857-SGZ | Aggarwal et al.<sup>64</sup> | AddgenePlasmid #178330 |
| **Chemicals, Peptides, and Recombinant Proteins** |  |  |
| Papain | Worthington Biochemical | LK003178 |
| N-21 | Bio-techne | AR008 |
| 6-cyano-7-nitroquinoxaline-2,3-dione (CNQX) | Tocris | 1045 |
| D,L-2-amino-5-phospho-novaleric acid (AP5) | Tocris | 0106 |
| Protease inhibitor cocktail | Merck | P8849 |
| Bafilomycin A1 | Cayman Chemical Company | 11038 |
| **Commercial Culture Media** |  |  |
| Minimum Essential Medium | Thermo Fisher Scientific | 51200038 |
| Neurobasal Medium | Thermo Fisher Scientific | 21103049 |
| BrainPhys<sup>TM</sup> Neuronal Medium | STEMCELL<sup>TM</sup> Technologies | 05792 |
| Advanced DMEM | Thermo Fisher Scientific | 12634-010 |
| **Critical Commercial Assays** |  |  |
| NEBuilder® HiFi DNA Gibson Assembly Master Mix | New England Biolabs | E2621 |
| PureLink™ Expi Endotoxin-Free Maxi Plasmid Purification Kit | Thermo Fisher Scientific | A31231 |
| p24 ELISA ZeptoMetrix kit | Merck | 0801111 |
| Pierce™ Rapid Gold BCA Protein Assay Kit | Thermo Fisher Scientific | A53225 |
| Clarity ECL Western Blotting Substrate | BioRad | 1705060 |
| **Software** |  |  |
| ImageJ | National Institute of Health | https://imagej.nih.gov/ij/ |
| GraphPad Prism 9.0.0 | GraphPad Software | https://www.graphpad.com/prism |
| Benchling | Benchling | https://benchling.com/ |
| Image Lab software 6.1.0 | BioRad | https://www.bio-rad.com/ |

### Animals

Wild-type Sprague-Dawley rats (Crl:CD(SD)) bred by Charles River Laboratories in accordance with the International Genetic Standard Protocol (IGS) served as the animal model for this study. Depending on the experimental requirements, postnatal pups or embryos were collected for primary culture preparations. All procedures complied with the European Directive 2010/63/EU and French Decree No. 2013-118 on the protection of animals in scientific research, and received approval from the local ethics committee (Comité d’éthique N°5 Darwin).

### Primary co-culture of postnatal cortical neurons and astrocytes for imaging experiments

Imaging experiments were performed on primary co-cultures of cortical neurons and astrocytes prepared from P0–P2 mixed-gender rats. After sacrifice, brains were dissected in ice-cold HBSS supplemented with 20% fetal bovine serum (HBSS-FBS) to isolate the cerebral cortices. Tissue was cut into small pieces and washed twice with HBSS-FBS and twice with HBSS, then incubated in a trypsin-based digestion solution containing DNase I (Merck, D5025) for 10 min at room temperature (RT). Trypsin (Merck, T1005) was neutralized by addition of HBSS-FBS, followed by two washes with HBSS-FBS and two washes with HBSS. Tissue was then transferred to a dissociation solution (HBSS supplemented with 5.85 mM MgSO_4_) and mechanically dissociated into single cells by gentle continuous pipetting. Cells were pelleted by centrifugation at 13,000 rpm for 10 min at 4°C, resuspended in HBSS, and pelleted again under the same conditions. The final pellet was resuspended in warmed homemade *plating media* consisting of MEM (Thermo Fisher Scientific, 51200038) supplemented with 20 mM glucose (Merck, G8270), 0.1 mg/ml transferrin (Merck, 616420), 1% GlutaMAX (Thermo Fisher Scientific, 35050061), 24 µg/ml insulin (Merck, I6634), 10% FBS (Thermo Fisher Scientific, 10082147) and 2% N-21 (Bio-techne, AR008). Cells were plated at 40,000 cells per cloning cylinder within sterilized cloning cylinders (Merck, C7983) placed on 25 mm coverslips (Warner Instruments, 640705) previously coated with 0.1 mg/ml poly-ornithine (Merck, P3655). After 2 days, plating media was replaced with a *feeding media* of identical composition except containing 5% FBS and 2 µM cytosine β-D-arabinofuranoside (Merck, C6645) to limit glial proliferation. Cultures were maintained at 37°C in a humidified 95% air/5% CO2 incubator and used for imaging experiments between DIV12 and DIV21.

### Primary culture of embryonic cortical neurons for protein extraction

Western blot experiments were performed on primary cultures of embryonic cortical neurons, containing exclusively neurons and no astrocytes. Pregnant wild-type Sprague-Dawley (Crl:CD(SD)) rats were purchased from Charles River Laboratories. At embryonic day 18 (E18), euthanasia by CO_2_ and embryonic sac extraction were performed by certified veterinarians at the ICMice phenopark animal core facility (Paris Brain Institute). Embryos were sacrificed and brains were dissected in ice-cold HBSS-FBS to isolate the cerebral cortices. Tissue dissociation followed the same protocol as described for postnatal cultures, except that cortical tissue digestion was performed with a papain-based solution (Worthington Biochemical, LK003178) containing DNase I for 30 min at 37°C. After the final centrifugation, cells were resuspended in growth medium adapted from Loh et al.^65^, consisting of MEM supplemented with 2 mM L-glutamine (Thermo Fisher Scientific, 25030024), Neurobasal medium (Thermo Fisher Scientific, 21103049), 5% FBS, 2% N-21 and 0.5% GlutaMAX. Neurons were plated at 2 million cells per 60 mm dish previously coated with 0.1 mg/ml poly-D-lysine (Merck, P2636). At DIV5, culture medium was partially replaced with BrainPhys™ Neuronal Medium supplemented with 2% SM1 (STEMCELL™ Technologies, 05792), 12.5 mM glucose and 10 µM 5’-fluoro-2’-deoxyuridine (FUDR; Thermo Fisher Scientific, 10144760) to suppress glial cell growth. Medium was subsequently refreshed every 4–5 days. Lentiviral transduction with constructs of interest was performed at DIV6–7, and cultures were maintained until DIV15, at which point cells were harvested for protein extraction.

### Gene constructs

To generate the pHluorin-tagged organizer library, each secreted trans-synaptic organizer was synthesized and cloned to be expressed under the CamKII promoter. Gene-synthesized sequences were obtained from GenArt Thermo Fisher (rat c1ql1, c1ql3, c1ql4, NXPH1 and Noelin1; mouse c1ql2 and Cbln4), GenScript (rat NPTX2, TIMP3 and CA10), and VectorBuilder (rat Cbln2, Noelin2, Noelin3, CRTAC1 and CA11; mouse FAM19A1 and FAM19A2). All constructs were fused at their C terminus to pHluorin through a short flexible linker (SGSTSGGSGGTG). This linker was selected because it had previously been shown to not alter the function of the trans-synaptic organizer LGI1^16^. All proteins used this linker except for Cbln1, where we used the linker previously published^15^. The plasmids NPY-pHluorin and BDNF-pHluorin were based on constructs kindly provided by Matthijs Verhage^27,57^. Both were cloned under the CaMKII promoter and fused at their C-terminus to pHluorin through the linkers TVPRARDPPV and KPVM, respectively. The plasmids to express mRuby3-Synapsin1a and Synaptophysin-pHluorin were a gift from Timothy A. Ryan (Weill Cornell Medical College, New York). The construct expressing vGlut-pHluorin (vGlut1-pH)^63^ under the CamKII promoter was a gift from Dr. Sung Hyun Kim (Kyung Hee University). The plasmid to express NPTX1-pH was generated in previous work from our lab^17^. All shRNA constructs were designed in the lab and generated by Vector Builder using the miR30-Based shRNA backbone under the CamKII (short) promoter and the blue fluorescent tag mTagBFP2. The target sequences against rat Syntaxin4 for triple shRNA were 5′-TGAGGTGTTTGTGTCTAATAT-3′, 5′-AGAAGCTGATGAGAATTATAA-3′ and 5′-TTCCAGAAGGTGCAGACAATT-3′. The target sequences against rat Rab3a for triple shRNA were 5′-CCTGTCACCCTATTTATTATT-3′, 5′-AGCGCCAAGGACAACATTAAT-3′ and 5′-CCAGCTCTGCCGTGGTATATT-3′. The target sequences against rat Snap47 for triple shRNA were 5′-TCATTGCTCCTGCACAGATTT-3′, 5′-CAACATGCATGAGCATGATAT-3′ and 5′-GAAGGAAGATGTTGATGATAT-3′. The target sequences against rat Bdnf for triple shRNA were 5′-CTCTCTATGGTAAAGATATTA-3′, 5′-TAAATTGCATGCTGCTTTAAT-3′ and 5′-TCTCATAGCGTTGGAATTAAA-3′. For the triple shRNA designed against rat Stx4_Rab3a_Snap47, the target sequences selected were 5′-TGAGGTGTTTGTGTCTAATAT-3′ (rStx4), 85′-AGCGCCAAGGACAACATTAAT-3′ (rRab3a), and 5′-TCATTGCTCCTGCACAGATTT-3′ (rSnap47). For the double shRNA designed against rat Rab27a_Ykt6, the target sequences selected were 5′-TATAGTGCTCTGCGGAAATAA-3′ (rRab27a) and 5′-TCCAAGCAGGTCGATAGAATA-3′ The sequence for the Scramble shRNA used as control in different experiments was 5′-TCTCCGAACGTGTCACGTTTC-3′^66^ .

### Neuronal transfections with calcium phosphate method

Transfections were performed on DIV6–7 postnatal cultures using the calcium phosphate method as previously described by Sankaranarayanan et al.^67^, with slight modifications. Cultures were washed once with unsupplemented Advanced DMEM (Thermo Fisher Scientific, 12634-010) and incubated for 1 h at 37°C. The transfection mixture (DNA-Ca^2+^-PO_4_ precipitate) was prepared by combining plasmid DNA (0.63 µg per dish of each construct when co-transfecting two plasmids), 2 M CaCl_2_ (Fisher, BP9742-10x5; final concentration 100 mM), UltraPure distilled water (Thermo Fisher Scientific, 10977-015) and 2X HEPES-buffered saline (composition per litre: 16 g NaCl, 0.7 g KCl, 0.38 g Na_2_HPO_4_·7H_2_O, 2.7 g glucose, 10 g HEPES, pH 7.20 adjusted at 37°C), with gentle vortexing after each addition. The mixture was then left to sit in the dark for 20 mins before being added to the cultures and incubated for 1 h at 37°C. To stop the reaction, cloning cylinders were removed and cells were washed with the surrounding feeding medium. This method yields sparse transfection efficiency (∼1%), enabling the study of fluorescence changes in individual presynaptic arborizations of single neurons during field stimulation. Imaging experiments were performed between 5 and 13 days post-transfection.

### Lentiviral and AAV production

Both lentiviral and AAV vector production were carried out by the iVector facility of the Paris Brain Institute under Biosafety Level 2 (BSL-2) conditions, authorized under a declaration of confined use of genetically modified organisms (containment class 2) issued by the French government. In both cases, transfection was performed using calcium phosphate in a medium containing chloroquine (Merck, 455245000). Cells were maintained at 37°C in a humidified 95% air/5% CO2 incubator and the transfection reaction was stopped by medium replacement 6 h post-transfection.

For lentiviral production, HEK293T cells were transfected with the constructs of interest alongside 3rd generation packaging plasmids (transfer and envelope), using vesicular stomatitis virus G glycoprotein (VSV-G) as the envelope protein. Supernatant was collected 48 h post-transfection, treated with DNase I and ultracentrifuged at 22,000 rpm for 90 min at 4°C using a Beckman Coulter ultracentrifuge (rotor SW28). The pellet was resuspended in 0.1 M PBS, aliquoted and stored at −80°C until use. Lentiviral titers were determined by p24 ELISA using the ZeptoMetrix kit (Helvetica Health Care, 0801008) and ranged from 8.7 × 10⁸ to 2.5 × 10⁹ viral particles per µl.

For AAV9 production, HEK293T cells were co-transfected with the transfer plasmid of interest together with pAAV-Helper and pRC2-[AAV9]. Cells and supernatants were harvested separately; cells were lysed and supernatants were precipitated with PEG8000-NaCl, then combined. Viral particles were purified by discontinuous iodixanol density-gradient ultracentrifugation, and the recovered fraction was buffer-exchanged into PBS supplemented with Pluronic F-68 using Vivaspin 100 kDa concentrators. The purified vector was aliquoted and stored at −80°C until use. Following DNase I treatment, vector genome (vg) titers were determined by droplet digital PCR (ddPCR) targeting the ITR sequences.

### Western Blotting

Embryonic cortical neurons were transduced at DIV6 with lentiviruses encoding DCV block (shStx4_Rab3a_Snap47) or shBdnf (∼1.68 × 10⁹ total viral particles per dish, 2 million neurons per dish). At DIV15, cells were harvested and lysed in RIPA buffer supplemented with 1× protease inhibitor cocktail (Merck, P8849) and 1 mM phenylmethylsulfonyl fluoride (PMSF; Roche, 10837091001). Protein concentration was determined using the Pierce Rapid Gold BCA Protein Assay Kit (Thermo Fisher Scientific, A53225). For gel-based analysis of whole lysates (Extended Data Fig. 3F), 20 µg of protein were combined with NuPAGE™ LDS Sample Buffer 4X (Thermo Fisher Scientific, NP0007) supplemented with 40 mM dithiothreitol (DTT; Merck, D9779), denatured for 5 min at 90°C and resolved on a 12% SDS-PAGE gel. Proteins were transferred onto a 0.22 µm nitrocellulose membrane (Amersham™ Protran, G10600080) using a Mini Trans-Blot Electrophoretic Transfer Cell (BioRad, 1703930) for 90 min at 100 V. Transfer quality was verified by staining with Ponceau S (0.1% w/v in 5% v/v acetic acid) for 1 min, followed by destaining with deionized water. Membranes were blocked with 10% milk (Merck, 70166) in TBS-T (0.2% Tween-20 in 1× Tris-buffered saline) for 1 h at RT, then incubated overnight at 4°C with gentle agitation with the following primary antibodies diluted in 10% milk: anti-Rab3 (Synaptic Systems, 107011; dilution 1:1000), anti-SNAP47 (Synaptic Systems, 111403; dilution 1:1500), anti-Syntaxin4 (Synaptic Systems, 110043; dilution 1:1000), anti-BDNF (Abcam, 226843; dilution 1:1000) and anti-β-actin (Thermo Fisher Scientific, PA5-85271,; dilution 1:3000). Membranes were washed four times with TBS-T (10 min per wash), incubated with goat anti-rabbit or anti-mouse IgG (H+L)-HRP conjugate secondary antibodies (BioRad, 1706515 and 1706516; dilution 1:5000) and washed again four times with TBS-T. Signal was detected using Clarity ECL Western Blotting Substrate (BioRad, 1705060) and imaged on a ChemiDoc Touch Imaging System (BioRad, 1708370). Each blot included a pre-stained protein molecular weight ladder (PageRuler 10–180 kDa, Thermo Fisher Scientific, 26616). Following chemiluminescence detection, ECL exposures were aligned to the colour image in Image Lab, allowing apparent molecular weights to be assigned to detected bands. For all targets, detected bands matched expected sizes according to UniProt.

### Multiplexed 3D-STORM assays

#### Fixation and immunostaining

Postnatal cortical neurons were plated on 18 mm coverslips (Superior Marienfeld, 0117580) previously coated with 0.1 mg/ml poly-ornithine at ∼220,000 cells per coverslip, using the plating and feeding media described above. At DIV5, neurons were transduced with lentiviruses expressing NPTX1-pHluorin, c1ql3-pHluorin or NPY-pHluorin (∼1.25 × 10⁸ total viral particles per coverslip). At DIV14, neurons were fixed and immunolabeled as previously described^68^. Briefly, neurons were fixed in freshly prepared 4% paraformaldehyde (PFA) in PEM buffer (80 mM PIPES pH 6.8, 5 mM EGTA, 2 mM MgCl_2_) for 10 min at 35°C. After three rinses in 0.1 M phosphate buffer (PB), neurons were blocked for 2–3 h at RT in immunocytochemistry buffer (ICC: 0.22% gelatin, 0.1% Triton X-100 in PB) and incubated with primary antibodies diluted in ICC overnight at 4°C. After three rinses in ICC, neurons were incubated with secondary antibodies diluted in ICC for 1 h at RT, followed by three rinses in ICC. Stained coverslips were stored in PB supplemented with 0.02% sodium azide at 4°C until imaging.

| ***Primary antibodies and labels*** | ***Dilution*** | ***Source*** |
|---|---|---|
| Chicken polyclonal anti-Map2 | 1:1000 | Synaptic Systems, 188006 |
| Mouse monoclonal anti-GFP | 1:500 | Abcam, Ab1218 |
| Rabbit polyclonal anti-GFP | 1:500 | Abcam, Ab290 |
| Guinea pig monoclonal anti-Synaptophysin | 1:400 | Synaptic Systems, 101308 |
| Rabbit polyclonal anti-Chromogranin B | 1:400 | Synaptic Systems, 259103 |
| Mouse monoclonal anti-Synaptobrevin2 | 1:200 | Synaptic Systems, 104211 |
| ***Secondary antibodies*** | ***Dilution*** | ***Source*** |
| Donkey anti-chicken DL405 | 1:100 | Jackson, 703-475-155 |
| Goat anti-guinea pig AF555 | 1:400 | Invitrogen, A21435 |
| Donkey anti-mouse AF647 | 1:150 | Invitrogen, A31571 |
| Donkey anti-rabbit AF647 | 1:150 | Invitrogen, A31573 |
| Donkey anti-rabbit CF680 | 1:150 | Biotium, BTM20820 |
| Donkey anti-mouse CF680 | 1:150 | Biotium, BTM20819 |

#### Image acquisition for spectral demixing STORM

Fixed, immunostained cells were secured to a silicone perfusion chamber (Electron Microscopy Sciences) filled with reducing imaging buffer (Smart Kit Buffer A and glucose oxidase, Abbelight; 2-mercaptoethylamine (MEA) diluted in 360mM HCl, Sigma #30070) fixed to a glass slide^68^. Prepared samples were mounted on a Nikon Eclipse Ti2 inverted microscope body (Nikon) equipped with a motorized stage, a piezo Z-stage (Mad City Labs), a focus stabilization system (Perfect Focus System, Nikon), and a 100X oil-immersion objective lens (1.49 NA, CFI SR HP Apochromat TIRF 100XC, Nikon). HiLO illumination was used to restrict illumination to ∼1 μm above the glass interface. Illumination was provided by two 640 nm continuous wave diode lasers (Oxxius) with a combined power between 300 and 400 mW measured at the back aperture. An ASTER module (Abbelight) scanned the beam in a 70 µm x 70 µm raster^69^, yielding a flat-top square illumination profile at the sample plane with a power density between 6.12 and 8.16 kW cm^-2^ in the imaged region of interest. Fluorophores in long-lived dark states were recovered with a 405 nm continuous wave diode laser in the same illumination beam line, at powers <15 mW measured at the back aperture. The microscope body, stage positions and filter wheel were controlled using NIS-Elements software (version 5.42.02, Nikon), while cameras and illumination lasers for SMLM acquisitions were controlled using NEO Live imaging software (version 2.16.3, Abbelight). Diffraction-limited epifluorescence images were acquired using an inline LED light source (CoolLED).

Fluorescence emission was detected in a split light path optimized for spectral demixing^70^. Briefly, emission signal was isolated with a quad-edge dichroic beamsplitter (Di03-R405/488/532/635-t3-25x36, Semrock) and stray light filtered further on a quad-band bandpass filter (FF01-446/510/581/703-25, Semrock). Astigmatic shaping of the PSF was achieved with a cylindrical lens, and a dichroic mirror (FF699-Fdi01-t3-25x36) divided the filtered emission into reflected and transmitted image paths, detected by two water-cooled 16 bit sCMOS cameras (ORCA-Fusion BT, Hamamatsu Photonics). Acquisition sequences of 512 x 512 pixels (pixel size 97 nm) were recorded for 60,000 frames at an exposure of 20 ms.

#### Data processing for spectral demixing STORM

Paired single molecule localizations were detected in the reflected and transmitted images using the globLoc fitting algorithm^71^, incorporated in the ‘fit_global_dualchannel’ module in the Super-resolution Microscopy Analysis Platform (SMAP)^72^. Candidate peaks were initially detected in each channel separately, with a dynamic factor of 1.7 and a minimum distance of 7 pixels between peaks. The global localization step was performed on a CUDA enabled NVIDIA GeForce RTX 3090 graphics processor, with a dual-channel cubic spline interpolated PSF model iterated up to 150 times on the candidate peaks to optimize Cramer-Rao bound localization statistics. Localization coordinates were subsequently manually classified into 2 channels according to the ratiometric distribution of photon intensity detected in the reflected and transmitted images. Drift correction was calculated using FFT-based cross-correlation on block-wise time series of the raw localizations. Positional aberrations introduced by the cylindrical lens astigmatism were corrected for by projective transformation of the localization coordinates, using a transform matrix which was previously calibrated from images of fluorescent beads both with and without the cylindrical lens in place. Localization coordinates were reconstructed as 2D images at 16 nm using the ImageJ ThunderSTORM plugin^73^ with thresholding below 5 detections to remove spurious signals with long-lived on states, and thresholding below 30 nm uncertainty in xy precision. The 2 channel 16 nm STORM reconstructions were overlaid with the corresponding epi-fluorescence images for full cellular context.

#### Data analysis for spectral demixing STORM

Synaptic regions of interest were selected from thresholded STORM localizations for protein targets and vesicle markers, and 3D reconstructions were prepared using the ImageJ ThunderSTORM plugin^73^. Resulting Z-stacks were rendered as 2 channel 3D volume models using ChimeraX v1.10 software^74^. The vop subtract operation was then used to generate a volume model representative of the overlapping region for the protein target and vesicle marker, subsequently compared against the total volume for the protein target model and expressed as a percentage.

### Live imaging of neurons

Live imaging assays of postnatal cortical neurons were performed between DIV12 and DIV21. Experiments involving shRNA-mediated knockdown of target proteins were performed at least 7 days post-transfection to ensure adequate protein silencing. Experiments were carried out on a custom-built epifluorescence microscope (Zeiss Axio Observer 3) coupled to an Andor iXon Life EMCCD camera (model IXON-L-897, chip cooled to −70°C). Fiber-coupled lasers of 488 nm (Coherent OBIS 488 nm LX, 30 mW) and 561 nm (Coherent OBIS 561 nm LS, 80 mW) were combined using a Coherent Galaxy Beam Combiner, and laser illumination was synchronized with image acquisition via a custom Arduino-based circuit. Neuron-astrocyte co-cultures grown on coverslips were mounted on a closed bath imaging chamber (Warner Instruments, RC-21BRFS) and imaged through a 40× Zeiss Plan-Neofluar oil immersion objective (NA 1.30, WD 0.21 mm). Field stimulation was delivered by passing 1 ms current pulses through the platinum-iridium electrodes of the stimulation chamber (Warner Instruments, PH-2), controlled by a stimulus isolator (WPI, Model A382) driven by the same Arduino-based circuit. Fluorescence changes were acquired at 5 Hz.

All experiments were performed at 36.5°C, maintained using a dual-channel temperature controller (Warner Instruments, TC-344C) regulating both the stimulation chamber (Warner Instruments, PH-2) and an in-line solution heater (Warner Instruments, SHM-6). Imaging solutions were perfused at 0.35–0.40 ml/min, with extracellular Ca2+ maintained at 2 mM throughout all experiments. The standard imaging solution was Tyrode’s solution composed of (in mM): 119 NaCl, 2.5 KCl, 2 CaCl_2_, 2 MgCl_2_, 20 glucose and 25 mM HEPES (pH 7.4 at 37°C), supplemented with 10 µM CNQX and 50 µM AP5. For morphological identification, axons were defined as neuronal projections extending beyond ∼500 µm from the cell body expressing mRuby3-synapsin1a in bouton-like structures, while dendrites were identified as thick proximal projections bearing dendritic spines.

Dynamic changes in imaging experiments were analyzed using the ImageJ plugin Time Series Analyzer V3. For experiments shown in Figure 1D, 150–200 regions of interest (ROIs) showing response to NH_4_Cl were selected as axonal regions with sufficient intracellular fraction that can potentially enable exocytosis. Among these, we manually identified those presenting exocytosis events during field stimulation of 600AP delivered at 40Hz^15^, calculating the percentage of exocytosis sites per axonal arborization by dividing the number of sites with exocytosis by the total number of axonal regions responsive to NH_4_Cl.

#### Intracellular fraction and pH estimates from pHluorin-tagged constructs

The intensity of pHluorin fluorescence at a particular time point depends on the fraction of pHluorin molecules existing in their deprotonated form, which is non linearly modulated by pH. To estimate the fraction of pHluorin molecules located at the surface or intracellularly within presynaptic sites, we measured fluorescence from quenched terminals at pH 5.5 in a solution buffered with MES and terminals in which total fluorescence is revealed by 50 mM NH_4_Cl, which allowed us to obtain the range of minimum and maximum possible fluorescence in each neuron. Assuming that the pKa of pHluorin is 7.1, we followed established protocols for estimating the number of molecules at the surface and intracellularly, enabling to also estimate pH of the intracellular fraction as previously described^67^.

#### Identification of univesicular and multivesicular exocytosis events

The robustness of exocytosis responses in pHluorin-tagged secreted organizers allows studying single bouton events with a sufficient signal to noise that in most occasions allows one to attribute fluorescence changes to univesicular or multivesicular exocytosis events. Exocytosis events were considered for our analyses if they fulfilled the following criteria: 1) it presents a stable baseline during at least 3 s before the fluorescence increase and 2) it presents an increase of ΔF/F at least 4.5 times the standard deviation of that baseline before exocytosis.

To determine whether events resulted from the exocytosis of one or multiple vesicles, we first established criteria to define univesicular release. Univesicular events were defined by a sharp fluorescence increase on the sub-second timescale, consistent with pHluorin exocytosis signals arising from the transition from pH ∼6.1 to 7.4 and the subsequent deprotonation of GFP, both of which occur on the millisecond timescale^75^. Accordingly, we considered an exocytosis event to be univesicular when the full fluorescence increase from baseline to peak occurred within 0.5 s or less. This threshold is set by the temporal resolution of our imaging frequency (5 Hz). Representative responses are shown in Extended Data Fig. 2B. Events were classified as multivesicular exocytosis events when, during stimulation, two or more complete fluorescence increases from baseline to peak were detected, each occurring within 0.5 s or less (Extended Data Fig. 2B) or when fluorescence increased by more than 4.5 times the standard deviation of baseline fluorescence but could not be classified as containing only one exocytosis event according to the criteria described above. Using this criteria we also quantified time elapsed between the start of electrical stimulation and exocytosis detection, which provided us with the exocytosis delay stimulus onset shown in Figure 2A, B.

#### Organellar proton leak measurements using pHluorin

SVs contain neurotransmitter transporters that generate a steady-state H⁺ leak, which is counteracted by vesicular H⁺-ATPase (vATPase) activity^53^. Acute inhibition of vATPases with bafilomycin A1 unmasks this H⁺ leak, which can be quantified using pHluorin as a readout of intraluminal pH. pHluorin-tagged proteins of interest and mRuby3-Synapsin1a were imaged before and after continuous perfusion of bafilomycin A1 (500 nM in Tyrode’s solution) for 30 min. To quantify the effect, fluorescence values from the post-treatment images were normalized to the average fluorescence of the pre-treatment baseline images. These values were further normalized to the corresponding mRuby3–Synapsin1a fluorescence in the red channel, which remained constant before and after treatment, serving as an internal control. These final values are denoted as vesicular H^+^ leak (F_baf_ / F_0_).

#### Glutamate release measurements

Glutamate release was measured in control (shScramble) and DCV block neurons co-expressing the glutamate sensor iGluSnFR3^64^. Fluorescent changes were quantified at varicosities of axonal regions that were at least 500 μm away from the soma, averaging responses from 15-40 boutons per neuron. Imaging was performed using the same epifluorescence microscope described above, where single action potentials were elicited by 1 ms field stimulation and fluorescence changes in iGluSnFR3 were acquired at 350 Hz.

#### Estimation of synapse numbers along axons

To estimate synapse number, neurons expressing the synaptic marker mRuby3-Synapsin1a together with scramble, DCV block or BDNF shRNAs. These shRNA vectors co-expressed cytosolic mTagBFP2, used as a cytosolic filler to identify axons. In rescue conditions, 50 ng/ml of BDNF was added to the culture medium at DIV7. Images for synapse quantification were acquired between DIV14 and DIV21. Using ImageJ, segmented lines were manually drawn along axons in the BFP channel and plot profiles were generated for the corresponding mRuby3-Synapsin1a signal. Synaptic puncta were identified as peaks in mRuby3 fluorescence exceeding 3.5 times the inter-synapse fluorescence of the axon. Synapse number was expressed as the number of synaptic puncta per 100 µm of axonal length.

#### Spatial distribution of exocytosis events: synaptic boutons versus axonal regions

To determine the spatial distribution of exocytosis events along neuronal processes, neurons co-expressing a pHluorin-tagged protein of interest and the presynaptic marker mRuby3-Synapsin1a were stimulated with 600 action potentials at 40 Hz. Regions of interest (ROIs) were manually drawn for all detected pHluorin exocytosis events, including uni- and multivesicular events. The same ROIs were then superimposed onto the mRuby3-Synapsin1a image to classify each exocytosis event as either synaptic (occurring at a bouton positive for mRuby3-Synapsin1a) or axonal, occurring in a Synapsin-negative axonal region. For each pHluorin-tagged protein, the proportion of synaptic and axonal exocytosis events was expressed as a percentage of the total number of events detected across all recordings.

### Statistics and reproducibility

Statistical analyses were performed using GraphPad Prism v8 for Windows. For each dataset, distributional assumptions were assessed using the Shapiro-Wilk test and inspection of residuals, and parametric or non-parametric tests were selected accordingly. The statistical tests used, sample sizes (n) and exact P values are reported in the figure legends. Data are shown as mean ± s.e.m. For experiments with more than two groups, data were analysed by ANOVA, or by Kruskal–Wallis test for non-parametric data, followed by the appropriate post hoc multiple-comparison corrections as specified in the figure legends. For western blot quantifications, band intensities were first normalized to the corresponding loading control and then expressed relative to the matched control condition within the same blot. Because this normalization defines the control value as 1, statistical significance was assessed by testing normalized ratios against a theoretical value of 1 using two-tailed one-sample t-tests, as specified in the figure legends.

In each figure, n denotes independent biological replicates. For single-neuron measurements, each biological replicate is considered a single neuron. For super-resolution single-bouton measurements, each biological replicate is considered a single bouton. Multiple measurements made from the same biological sample (for example, multiple fields of exocytosis in single axon or repeated runs from the same lysate) were treated as technical replicates, which were averaged within each biological replicate and were not used to increase n. All key findings were reproduced in at least three independent experiments unless otherwise indicated. Uncropped western blots corresponding to the cropped panels shown in the figures are provided in the Supplementary Information.

## Acknowledgements

We thank Kahina Boumendil and Annachiara Minardi for technical assistance. J.d.J.S. is funded by the Paris Brain Institute Diane Barriere Chair in Synaptic Bioenergetics (ICM Foundation), an ERC Consolidator Grant (MitoTransmitters, European Research Council; ERC-StG-101231188), a Kavli Exploration Award (Kavli Foundation, USA), a PRC grant from the Agence Nationale de la Recherche (ANR-24-CE16-0221) and a 2024 ATRAE grant (ATR2024-154480 funded by MICIU/AEI/10.13039/501100011033). Our study also acknowledges support by the Richard Mille Fund (RMF, Project DBS 2023-2028) attributed to J.d.J.S and N.R. and supporting M.F. C.P-C. was the recipient of a postdoctoral fellowship from the Fundacion Martin Escudero. E.C. was supported by a CIHR Michael Smith Foreign Study Supplement. Part of this work was carried out on the ICV-3C core facility (RRID:SCR_028048) of Paris Brain Institute, and we thank all technical staff involved. C.L. would like to acknowledge funding by the Agence Nationale pour la Recherche (ANR-20-CE16-0021, ANR-21-CE42-0015, ANR-24-CE13-7996) and the Fédération pour la Recherche sur le Cerveau (AOE 16 “Espoir en tête” 2021 to C.L.); C.L. also thanks to the Neuro-Cellular Imaging Service and Nikon Center for Neuro-NanoImaging at INP, funded by CPER-FEDER (PlateForme NeuroTimone PA0014842).

## Author contributions

Conceptualization, C.P-C. and J.d.J-S.; methodology, C.P-C. and J.d.J-S.; investigation, C.P-C., M.F., E.C., R.G., C.P. and C.L.; formal analysis, C.P-C., E.C., R.G., C.P. and C.L.; STORM sample preparation, image acquisition, data processing, analysis and interpretation, C.P. and C.L.; funding acquisition, C.P-C., N.R. and J.d.J-S.; project administration and supervision, J.d.J-S.; writing – original draft, C.P-C. and J.d.J-S.; writing – review and editing, all authors.

---

**Extended Data Figure 1.**
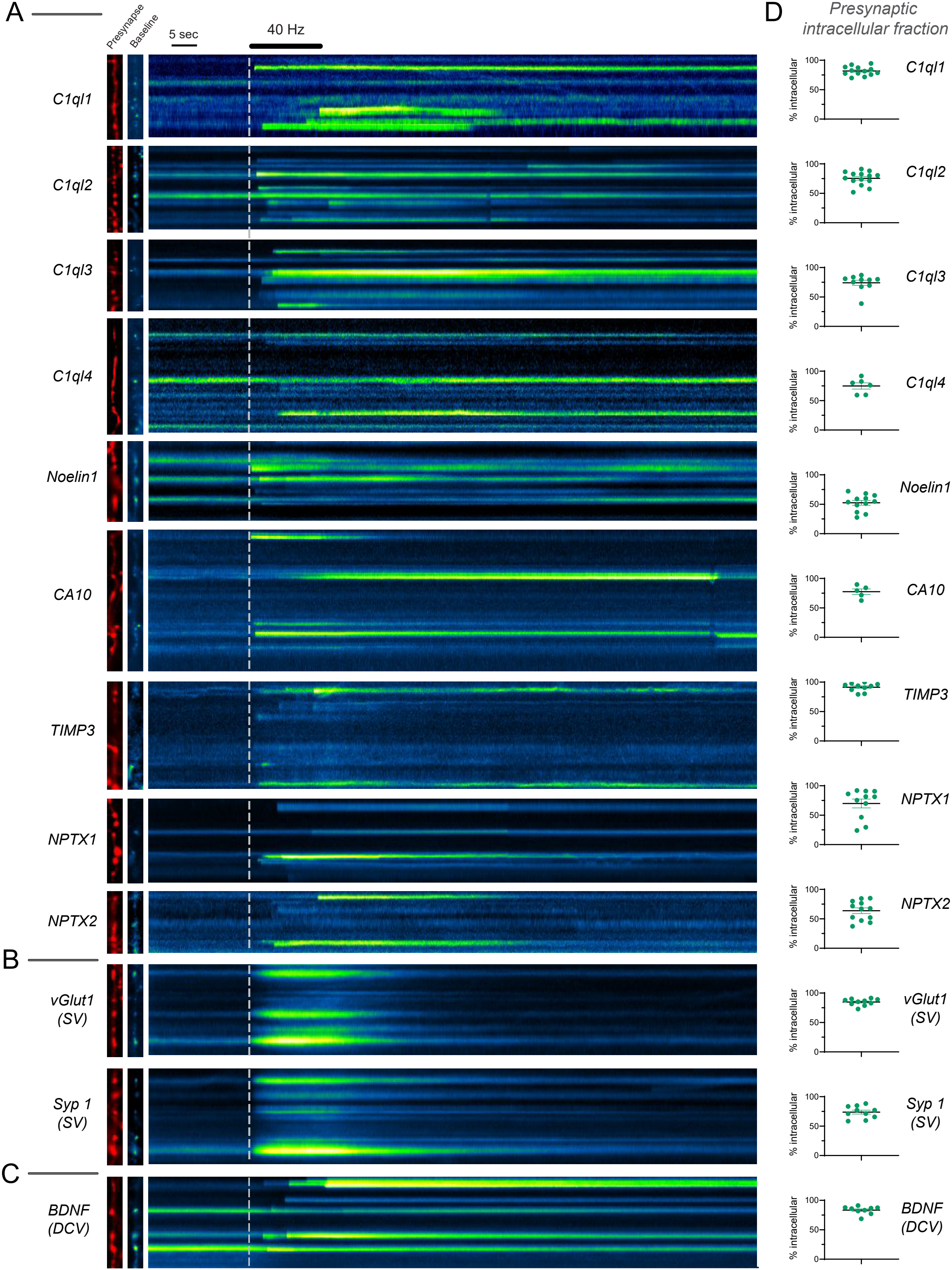
Representative examples of presynaptic exocytosis of secreted trans-synaptic organizers, DCV cargo and SV markers. **A–C)** Presynaptic boutons identified by mRuby3–Synapsin1a are shown in red (left column). Fluorescence of pHluorin-tagged proteins is shown at rest (baseline, middle column) and during a 600 AP at 40 Hz stimulus displayed as a kymograph (right column; pseudocolor scale indicates low to high fluorescence intensity). Timescale bar, 5 s. Representative examples are shown for secreted trans-synaptic organizers C1ql1, C1ql2, C1ql3, C1ql4, Noelin1, CA10, TIMP3, NPTX1 and NPTX2 **(A)**, for SV markers vGlut1 and Syp1 **(B)**, and for the DCV cargo BDNF **(C)**. **D)** Presynaptic intracellular fraction of each pHluorin-tagged protein shown in A–C, calculated from the NH_4_Cl dequenching protocol described in the Methods. Data are represented as mean ± s.e.m and each n represents the average intracellular fraction from an individual presynaptic arborization.

**Extended Data Figure 2.**
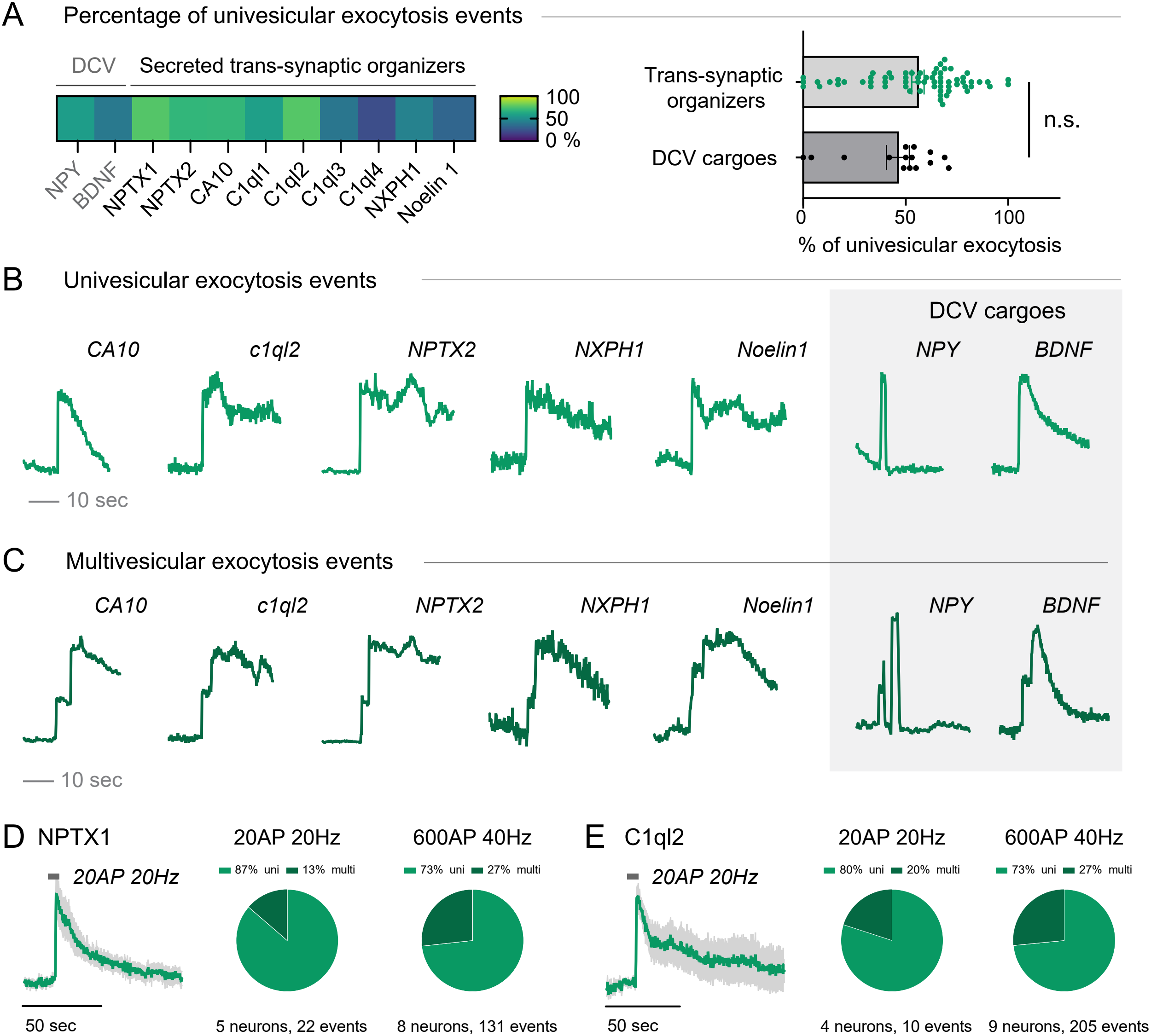
Univesicular and multivesicular exocytosis of secreted trans-synaptic organizers. **A)** Left, mean percentage of univesicular exocytosis events (compatible with single vesicle fusion) for each pHluorin-tagged trans-synaptic organizer and DCV cargoes. Values were calculated at individual presynaptic arborizations and averaged across neurons. Data are represented as a color-coded matrix, with the color scale indicating the percentage of univesicular exocytosis from 0 to 100%. Right, statistical comparison of the percentage of univesicular exocytosis events between trans-synaptic organizers and DCV cargoes. Statistical significance was assessed using a two-tailed Mann–Whitney U-test (n.s. P = 0.0719; n = 66 organizers and 15 DCV cargo neurons). **B–C)** Representative traces of univesicular **(B)** and multivesicular **(C)** exocytosis events during 600 AP at 40 Hz stimulation for secreted trans-synaptic organizers of different families (CA10, C1ql2, NPTX2, NXPH1 and Noelin1) and DCV cargoes (NPY and BDNF). Responses are normalized to the maximum peak fluorescence in each trace. Timescale bar, 10 s. **D–E)** Left, averaged ΔF/F responses of NPTX1-pHluorin **(D)** and C1ql2-pHluorin **(E)** evoked by physiological firing at 20 AP at 20 Hz. Right, pie charts showing the proportion of univesicular and multivesicular exocytosis events at 20 AP 20 Hz and 600 AP 40 Hz stimulation. For NPTX1: 20 AP 20 Hz, 87% univesicular and 13% multivesicular (5 neurons, 22 events); 600 AP 40 Hz, 73% univesicular and 27% multivesicular (8 neurons, 131 events). For C1ql2: 20 AP 20 Hz, 80% univesicular and 20% multivesicular (4 neurons, 10 events); 600 AP 40 Hz, 73% univesicular and 27% multivesicular (9 neurons, 205 events). Data are represented as mean ± s.e.m.

**Extended Data Figure 3.**
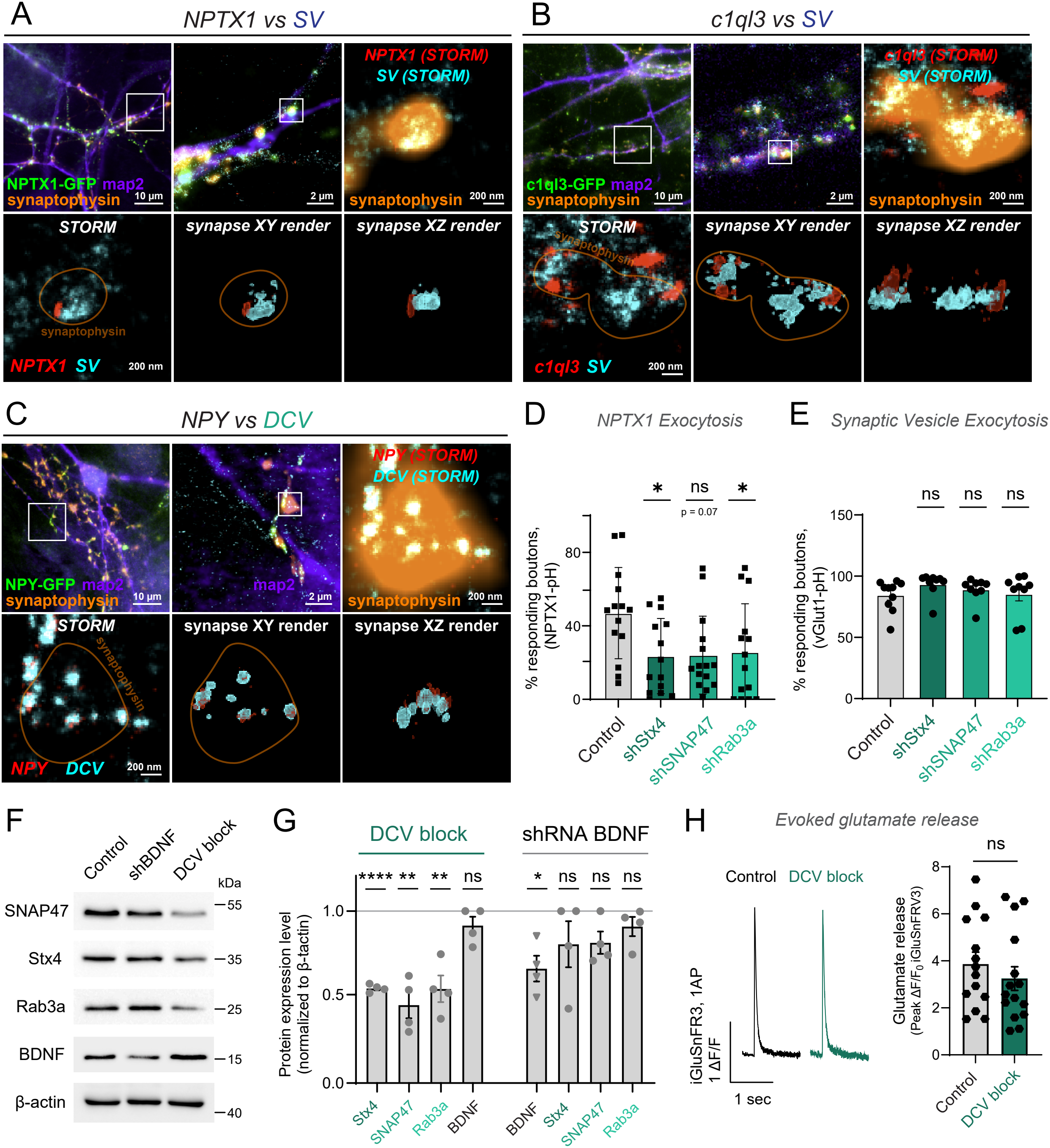
Presynaptic DCVs mediate organizer secretion and can be selectively silenced without affecting glutamate release. **A–C)** Representative images of neurons expressing NPTX1-pHluorin **(A)**, C1ql3-pHluorin **(B)** or NPY-pHluorin **(C)** immunolabeled for GFP, MAP2 and synaptophysin. Zoomed 3D-STORM images show presynaptic NPTX1, C1ql3 or NPY colocalization with VAMP2 (SV marker) for panels A and B, or with Chromogranin B (DCV marker) for panel C, displayed as raw STORM images and XY/XZ renders. Scale bars, 10 µm, 2 µm and 200 nm as indicated in each image. **D)** Percentage of responding boutons expressing NPTX1-pHluorin in control neurons and following individual knockdown of Stx4, SNAP47 or Rab3a. Statistical significance was assessed using a Kruskal–Wallis test (P = 0.0386; n = 14, 14, 15 and 14 neurons for control, shRNA Stx4, SNAP47 and Rab3a, respectively; H = 8.387), followed by Dunn’s multiple-comparisons test: control vs. shStx4, *P = 0.0480; control vs. shSNAP47, n.s. P = 0.0754; control vs. shRab3a, *P = 0.0437.**E)** Percentage of responding boutons expressing vGlut1-pHluorin in control neurons and following individual knockdown of Stx4, SNAP47 or Rab3a, showing that SV exocytosis was unaffected by any of the individual knockdowns. Statistical significance was assessed using a Kruskal–Wallis test (n.s. P = 0.1033, H = 6.18; n = 10 (control), 9 (shStx4), 9 (shSNAP47) and 9 (shRab3a) neurons). **F)** Representative western blots showing protein expression levels of SNAP47, Stx4, Rab3a and BDNF in control, shBDNF and DCV block neurons. β-actin is shown as a loading control. **G)** Quantification of protein expression levels, normalized to β-actin, in DCV block and shRNA BDNF conditions. Values were normalized to the corresponding control condition, set to 1. Statistical significance was assessed using a two-tailed one-sample t-test against the reference value of 1. For DCV block: shStx4, ****P < 0.0001, t(3) = 40.08; shSNAP47, **P = 0.0058, t(3) = 7.090; shRab3a, **P = 0.0099, t(3) = 5.865; BDNF, ns P = 0.1998, t(3) = 1.639. For shRNA BDNF: BDNF, *P = 0.0207, t(3) = 4.484; Stx4, n.s. P = 0.2456, t(3) = 1.440; SNAP47, n.s. P = 0.0651, t(3) = 2.851; Rab3a, n.s. P = 0.2052, t(3) = 1.613. **H)** Left, representative iGluSnFR3 traces evoked by a single action potential in control and DCV block neurons. Right, quantification of evoked glutamate release showing no significant difference between control and DCV block conditions. Statistical significance was assessed using a two-tailed Mann–Whitney U-test (n.s. P = 0.3766; n = 14 and 15 neurons). Data are represented as mean ± s.e.m.

**Extended Data Figure 4.**
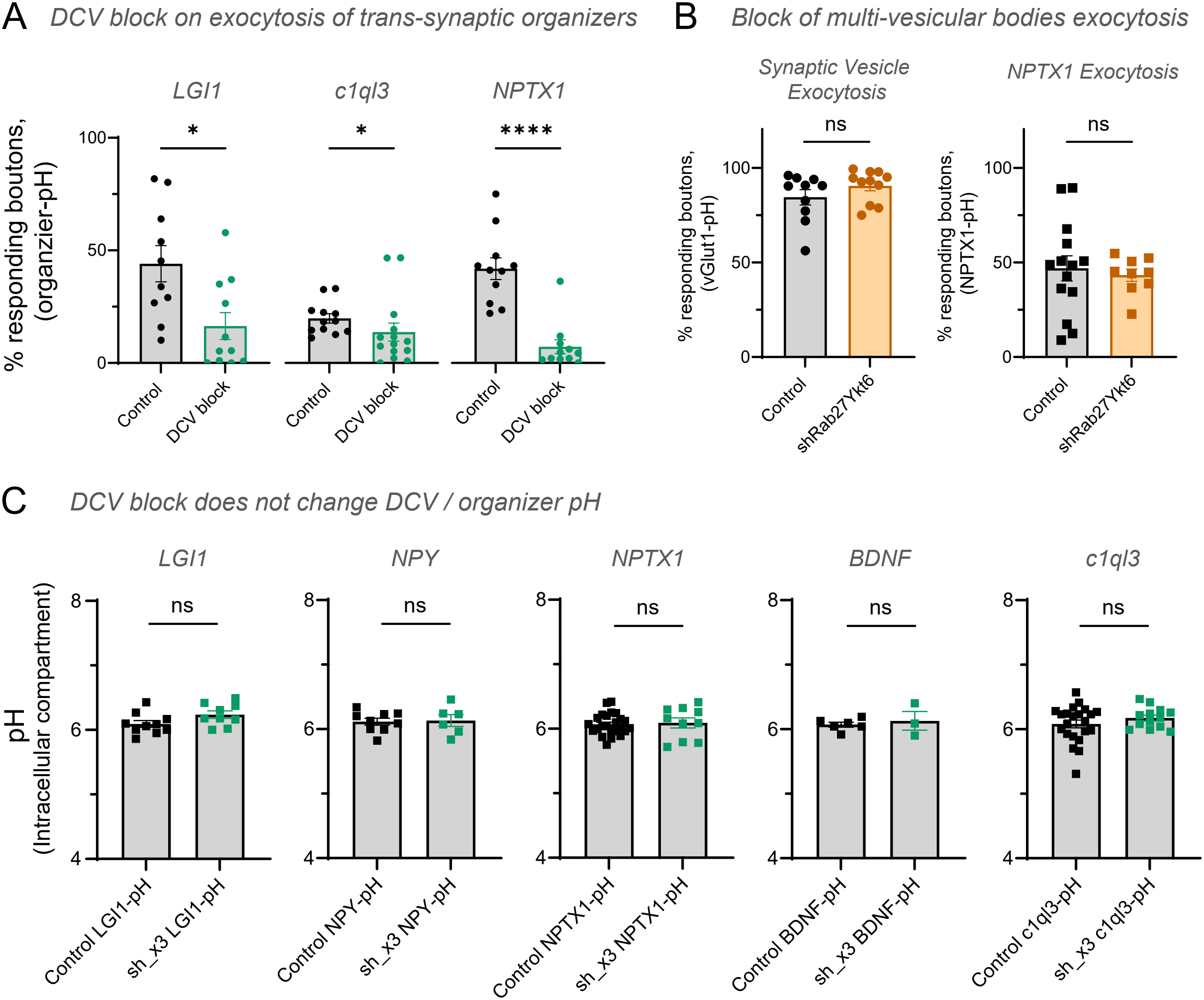
DCV block specifically impairs organizer exocytosis. **A)** Effect of DCV block on exocytosis efficiency of trans-synaptic organizers, measured as the percentage of responding boutons in neurons expressing LGI1-pHluorin, C1ql3-pHluorin or NPTX1-pHluorin. Statistical significance was assessed using a two-tailed Mann–Whitney U-test: control vs. DCV block for LGI1, *P = 0.0125, n = 10 and 11 neurons, U = 20; for C1ql3, *P = 0.0148, n = 12 and 14 neurons, U = 37; for NPTX1, ****P < 0.0001, n = 11 neurons for each condition, U = 4. **B)** Effect of combined knockdown of Rab27a and Ykt6 (shRab27Ykt6), which blocks multi-vesicular body exocytosis, on SV exocytosis (left, vGlut1-pHluorin) and organizer exocytosis (right, NPTX1-pHluorin). Statistical significance was assessed using two-tailed Mann–Whitney U-tests (vGlut1: ns P = 0.1517; n = 10 and 11 neurons; U = 34; NPTX1: n.s. P = 0.8291; n = 14 and 9 neurons; U = 59). **C)** Intraluminal pH of DCV and organizer-containing compartments in control and DCV block neurons, measured for LGI1-pHluorin, NPY-pHluorin, NPTX1-pHluorin, BDNF-pHluorin and C1ql3-pHluorin. DCV block did not induce any significant change in intraluminal pH for any of the reporters tested, confirming that the DCV block construct does not alter vesicle acidification. Statistical significance was assessed using two-tailed unpaired t-tests; LGI1: n.s. P = 0.0802, t(17) = 1.860; n = 10 and 9 neurons; NPY : n.s. P = 0.8591, t(13) = 0.1811; n = 9 and 6 neurons; NPTX1: n.s. P = 0.7655, t(32) = 3.008; n = 24 and 10 neurons; BDNF: n.s. P = 0.0645, t(7) = 0.5435; n = 6 and 3 neurons; c1ql3: n.s. P = 0.2914, t(33) = 1.072; n = 22 and 13 neurons. Data are represented as the mean ± s.e.m.

